# Extracellular protein profiling for compound mode-of-action analysis

**DOI:** 10.64898/2026.12.07.771928

**Authors:** Mariam Grigoryan, Nathaniel Robichaud, Neil Zhao, Guillaume Ollitrault, Jaime H. Cheah, Adam Skepner, Christine E. Crute, Beth A. Cimini, David Rouquié, Vincent Vandewalle, Jonathan Z. Sexton, Erin Weisbart, Joshua Harrill, Andreas Bender, Milad Dagher, Shantanu Singh, Anne E. Carpenter, Jessica D. Ewald

**Affiliations:** University Côte d’Azur (Laboratory J.A. Dieudonné), Inria (Team MAASAI), CNRS, Nice, France; Nomic Bio, The Center for the Development of Therapeutics, Montréal, Canada; University of Michigan, Department of Pathology, Ann Arbor, USA; European Bioinformatics Institute, European Molecular Biology Laboratory, Hinxton, UK; Center for the Development of Therapeutics, Broad Institute of MIT and Harvard, Cambridge MA, USA; Health and Environmental Sciences Institute, Washington DC, USA; Imaging Platform, Broad Institute of MIT and Harvard, Cambridge MA, USA; Bayer Crop Science, Toxicology Data Science Department, Valbonne, France; Department of Internal Medicine, Division of Gastroenterology, University of Michigan Medical School, Ann Arbor, MI, USA; Corteva Agriscience, Indianapolis, IN; Department of Medicine and Center for Biotechnology, College of Medicine and Health Sciences, Khalifa University of Science and Technology, Abu Dhabi, United Arab Emirates

## Abstract

Chemical perturbations reshape the extracellular proteome through regulated secretion and stress- or injury-associated protein release. While analysis of the extracellular proteome might provide insights into compound mode-of-action, large-scale analysis of chemically-induced proteomic responses has been limited to date, largely due to cost and experimental complexity constraints. Here, we used scalable nELISA-based protein profiling to quantify the absolute concentrations of 984 proteins in the cell media of HepaRG cells exposed to 28 compounds across ten concentrations, and paired these measurements with Cell Painting on the same cells to provide intracellular context. Most detected proteins (650/895, 73%) showed a significant concentration-dependent response to at least one compound, and ten were perturbed by more than half of the compounds tested. Response direction depended strongly on baseline subcellular localisation, with secreted proteins predominantly decreasing and cytoplasmic and nuclear proteins predominantly increasing with compound concentration. The extracellular profiles contained specific mode of action signals, including increases in lysosomal proteins specifically following lysosome-disrupting compounds and distinct extracellular responses among apoptosis inducers that act through different mechanisms, as well as general cell stress and cytotoxicity-related signals that were shared across compounds at higher concentrations. Comparison with Cell Painting profiles showed that the two data types captured similar patterns at a high level: there were concordant bioactivity concentrations between the two data types based on the 25th-percentile point of departure (Pearson *r* = 0.68, *p* = 6.3 × 10⁻⁵), as well as concordant pairwise relationships among replicate-aggregated compound–concentration profiles (Pearson *r* = 0.63, permutation *p* = 1.0 × 10⁻⁴). Integrated latent factor analysis of the individual imaging and proteomics features showed that the two data types capture distinct treatment-associated patterns. These results indicate that extracellular proteomics and Cell Painting recover similar high-level patterns of bioactivity and treatment grouping while providing complementary information about the underlying biology. Therefore, extracellular protein profiling with nELISA technology provides a scalable and non-destructive approach for compound mode-of-action analysis, and is compatible with paired intracellular profiling that can add complementary biological context.

## Introduction

Cells actively secrete proteins in response to environmental and physiological cues, including chemical exposures, with the specific proteins released depending on the stimulus and cellular context. Proteins are secreted through the conventional ER–Golgi pathway, as well as through alternative release mechanisms including unconventional protein secretion, ectodomain shedding, and extracellular-vesicle release ^1^. These proteins perform diverse extracellular functions, including signalling between neighbouring cells and distant tissues, formation and remodelling of the extracellular matrix, and production of circulating proteins such as liver-derived plasma proteins ^1–3^. Secretory programmes vary across cell types and physiological states and change in response to perturbation, often in ways that reflect the underlying biological mechanism ^4,5^. Extracellular protein profiling after compound exposure could therefore provide a readout of treatment-induced signalling, inflammation, and tissue-repair processes, and more broadly of compound mode of action.

Proteins measured in the cell-culture media after exposure include more than actively secreted proteins. Mass-spectrometry-based studies have shown that they also contain substantial numbers of intracellular proteins released through basal cell turnover, cellular stress, or cell death ^6,7^. This expands the biological information available from extracellular profiling, where secreted proteins can report regulated cellular responses, and intracellular proteins can provide complementary information about stress and injury, including responses relevant to compound safety. Similar complexity is routinely leveraged in analysis of proteins in human plasma, where both actively secreted factors and intracellular injury markers provide information about tissue-specific biological processes associated with various diseases ^8,9^. At the same time, this mixture complicates interpretation because prior knowledge of the precise subcellular locations for all proteins in all cell types is incomplete. Therefore it is usually not known whether an increase in extracellular abundance reflects active secretion, leakage of an intracellular protein following cellular damage, or some combination of these processes ^1,6^.

One way to provide this context is to profile both intracellular and extracellular compartments from the same samples, but doing so requires two parallel proteomic measurements and substantially increases experimental complexity and cost ^6,10^. A more scalable alternative is to pair extracellular proteomics with a less expensive measure of intracellular cell state, such as cell morphology measured by the Cell Painting assay, which uses multiplexed fluorescent staining and high-content imaging to capture hundreds to thousands of quantitative cellular features ^11,12^. Although Cell Painting does not allow direct comparison of intracellular and extracellular abundance for individual proteins, it provides complementary information about induced cytotoxicity and broader cellular responses that can contextualise the interpretation of extracellular protein changes.

Here, as part of the OASIS Consortium ^13^, we quantified 984 extracellular proteins in human HepaRG cells exposed to 28 compounds with diverse modes of action across ten concentrations using nELISA technology. The liver combines extensive secretory activity with a central role in xenobiotic metabolism, making liver-derived cells particularly well suited for studying extracellular protein responses to compound exposure. HepaRG cells retain key metabolic and secretory functions relevant to liver physiology ^14–16^. Following non-destructive collection of conditioned media, we profiled the same cell populations using Cell Painting, generating matched extracellular proteomic and intracellular morphological measurements. We used these data to determine how extracellular protein profiles respond across compound concentration series, whether they recover interpretable mode-of-action signals, and how intracellular morphology can support their interpretation.

## Results

### 1. Paired extracellular protein and morphological profiling captures diverse cellular responses at scale

#### 1.1 Paired profiling in HepaRG cells detects compound treatment-related effects

We exposed human HepaRG cells for 24 hours to 28 compounds across ten concentrations, eight positive controls tested at a single concentration, and DMSO, alongside untreated negative controls (**Table S1**). The compounds span diverse modes of action and include compounds reported to induce strong phenotypes in HepaRG cells ^17^ and compounds known to be bioactive without causing overt toxicity according to the LiverTox database ^18^ (**Table S1**). Following treatment, we collected the culture supernatant and quantified 984 proteins using nELISA ^19^. We then performed the Cell Painting assay ^20^ on the same cells (**Figure 1**). Cell Painting images were processed using CellProfiler ^12^, producing 5,695 interpretable morphological features describing properties including cell size, shape, intensity, and texture.

**Figure 1:**
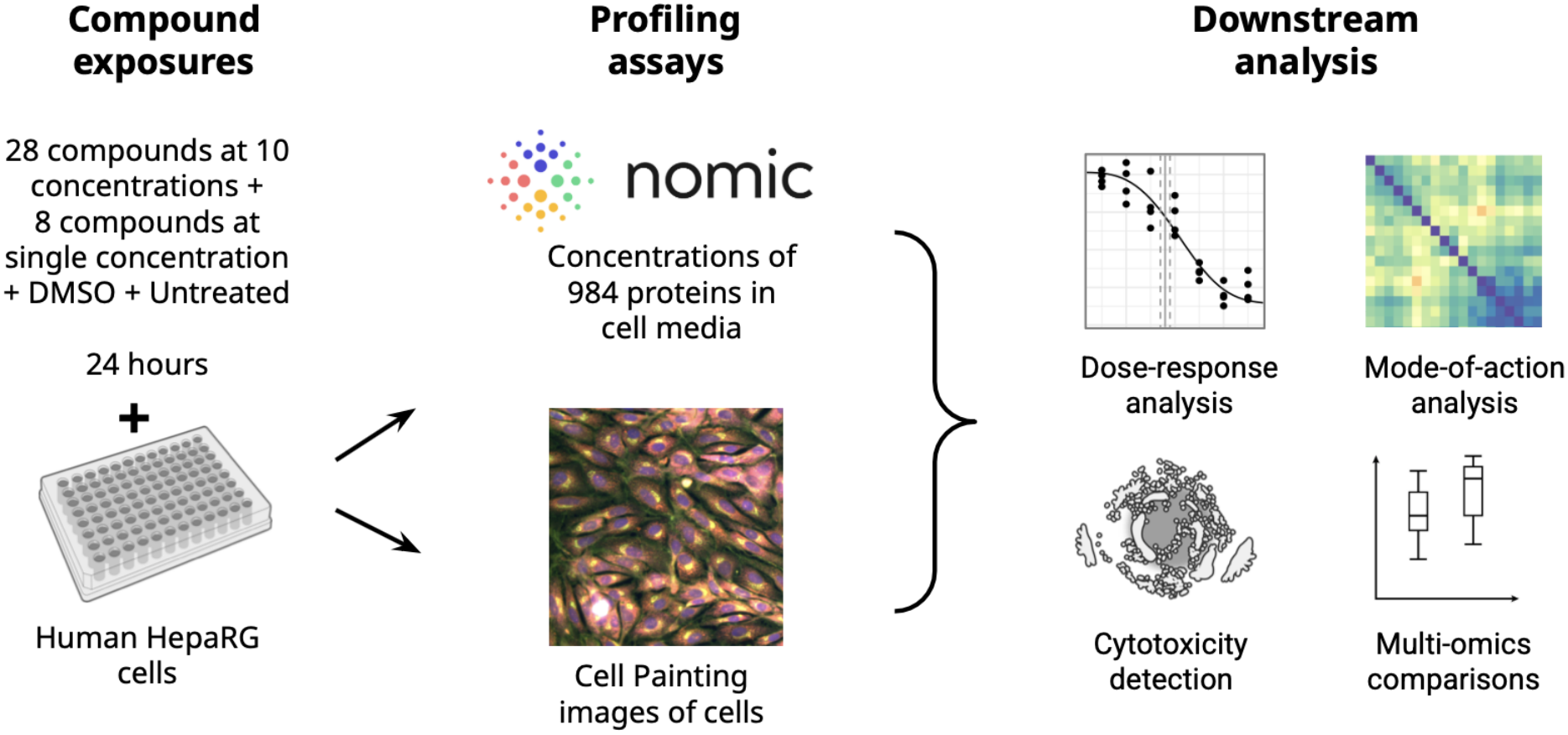
Conceptual overview of the study. Human HepaRG cells were exposed to 28 compounds across ten concentrations for 24 h. Secreted proteins were quantified in cell culture supernatants using nELISA, and the same cells were profiled by Cell Painting. The resulting proteomic and morphological datasets were used to characterize dose-response relationships, interpret compound mode of action, detect cytotoxicity-associated patterns, and assess the complementarity of the two profiling approaches.

We first evaluated the technical quality of the extracellular proteomic and Cell Painting datasets and examined their major sources of variation. This revealed that ten of the 280 compound–treated conditions (3.6%) had unexpectedly high nuclei counts (**Figure S1**). Inspection of the corresponding source-plate wells revealed compound precipitation, consistent with unsuccessful transfer to the cells; these conditions were therefore excluded from downstream analyses. Of the 984 proteins in the panel, 61 (6.2%) were not detected in any experimental condition, and were therefore filtered out. A further 28 proteins were excluded because of low bead counts, leaving 895 proteins for downstream analysis. On average, 42% of proteins were undetected in an individual well, with no systematic association between protein detection rate and plate or well position (**Figure S2**). This pattern is consistent with a broad panel in which many proteins are detectable only under particular treatment conditions ^21–24^. In both modalities, the leading principal components were associated primarily with compound concentration rather than plate or well position (**Figure S3, S4**), indicating that treatment-related variation exceeded the measured technical effects. To determine whether some of this concentration-dependent variation reflected changes in cell viability, we performed concentration–response analysis of nuclei counts from the Cell Painting data, which we previously showed to be consistent with conventional viability assays ^25^. Sixteen of 28 compounds (57%) showed dose-dependent decreases in nuclei count (**Figure S1**). Considering the proteomic data included GOT1/AST, a classic marker of hepatocyte cytotoxicity, we performed a similar concentration-response analysis of GOT1 release; Of these 16 compounds, 12 induced dose-dependent increases in GOT1 (**Table S2**). Together, these analyses indicate that the datasets are technically robust, with limited detectable plate- or position-related effects, and capture substantial compound- and concentration-associated biological variation.

#### 1.2 The profiled protein panel captures extracellular signalling and signatures of intracellular processes

We next characterised the biological scope of the protein panel using UniProt subcellular-location annotations and enrichment analysis with Reactome pathways. Of the 984 proteins, 523 (53%) were annotated as secreted, compared with approximately 10% of all human proteins. Many proteins were also annotated as localising to the plasma membrane (n = 486; 49%), cytoplasm (n = 196; 20%), or nucleus (n = 84; 9%). Because proteins can have multiple subcellular annotations, these categories were not mutually exclusive (**Figure 2A**). The panel of profiled proteins is enriched for Reactome pathways associated with signal transduction, immune-system processes, and extracellular-matrix organisation (Fisher’s exact test, FDR < 0.05; **Figure 2B** and **Table S3**). Overall, the panel is enriched for extracellular signalling but spans diverse cellular compartments.

**Figure 2.**
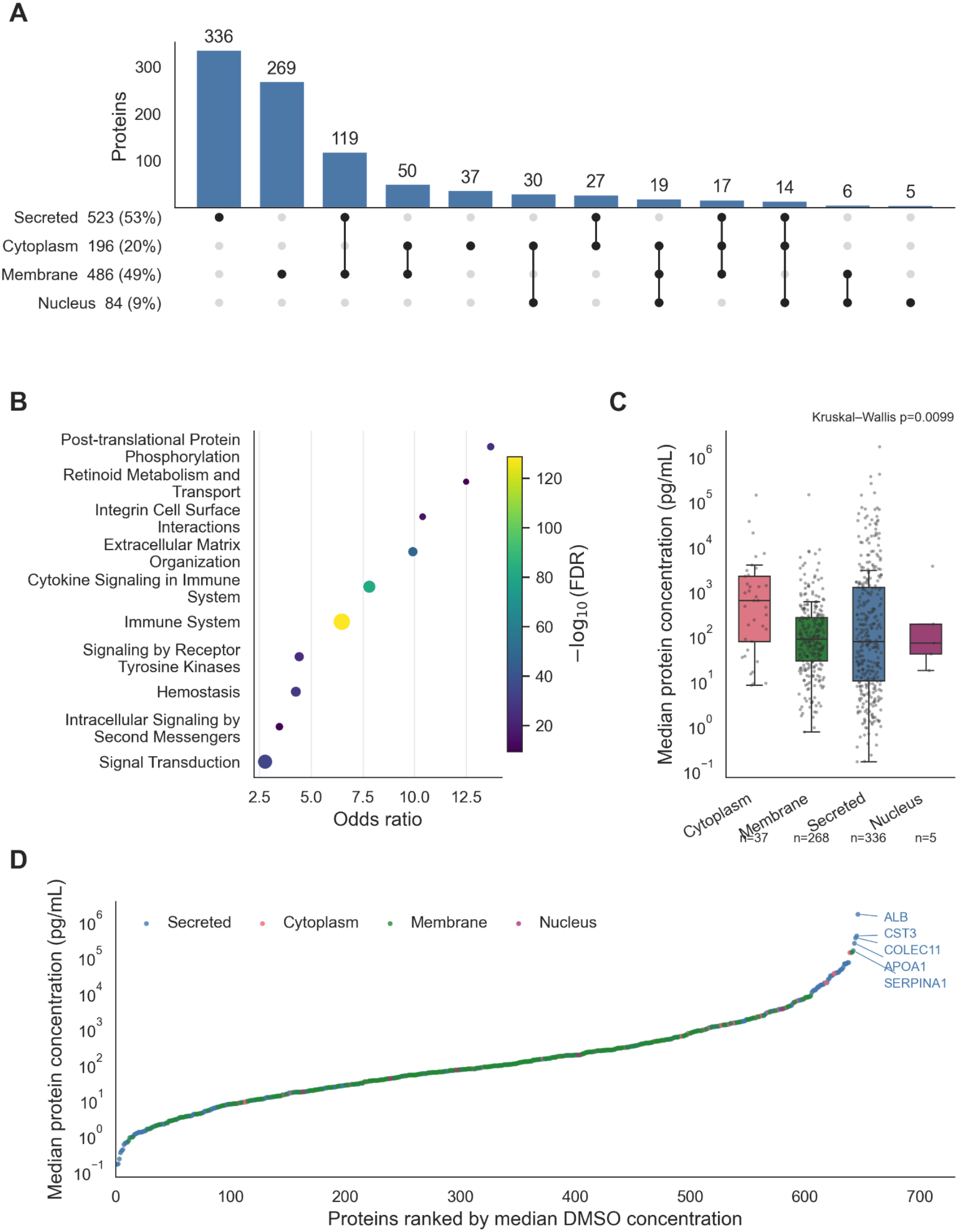
Composition and baseline extracellular concentrations of the 984-protein panel. (A) Overlap among UniProt annotations for secreted, membrane-associated, cytoplasmic, and nuclear proteins in the 984-protein panel. Vertical bars show protein counts for the 12 most frequent annotation intersections; connected points indicate the annotations contributing to each intersection. (B) Top ten results from Reactome enrichment analysis of the protein panel. Point size represents the number of panel proteins overlapping each pathway. (C) Baseline extracellular concentrations of proteins annotated exclusively as cytoplasmic, membrane-associated, secreted, or nuclear. Each point represents one protein and shows its median concentration across DMSO-control wells. Boxes indicate the median and interquartile range, with whiskers extending to 1.5 times the interquartile range. (D) Ranked baseline concentrations of the proteins shown in panel C. Proteins are ordered by their median concentration across DMSO-control wells and coloured according to their exclusive subcellular annotation. Concentrations are shown on a logarithmic scale, and the five most abundant proteins are labelled.

To assess how proteins from different cellular compartments contribute to the extracellular proteome, we examined whether their baseline concentrations in cell media differed according to their annotated subcellular location in negative control DMSO wells. For each protein exclusively annotated as secreted, cytoplasmic, membrane-associated, or nuclear, we calculated the median concentration across DMSO-control wells. Median baseline concentrations differed among the four groups (Kruskal–Wallis χ²(3) = 12.61, p = 0.0099; **Figure 2C**). Cytoplasmic proteins had the highest median concentration at 594 pg/mL, followed by membrane-associated proteins at 82 pg/mL, secreted proteins at 73 pg/mL, and nuclear proteins at 67 pg/mL. Although secreted proteins did not have the highest extracellular concentrations as a group, this category contained the five most abundant individual proteins, including the liver-derived plasma proteins albumin (ALB; 1,556,811 pg/mL), apolipoprotein A-I (APOA1; 239,289 pg/mL), and alpha-1-antitrypsin (SERPINA1; 147,772 pg/mL), consistent with previous observations from *in vitro* liver models ^15,26^. Although the higher concentrations of cytoplasmic and membrane-associated proteins may initially appear counterintuitive, the secreted category includes many low-abundance signalling and regulatory proteins whose release is stimulus-dependent, consistent with their low detection levels under baseline conditions ^27^. Together, these results show that extracellular proteomic profiling of HepaRG cells captures classical liver-secretory activity and extracellular signalling while also providing a window into membrane-associated and intracellular biology.

### 2. Extracellular protein profiles are compound- and concentration-specific

#### 2.1 Extracellular protein levels have dose-dependent responses to compound exposure

We next applied dose-response analysis to each individual protein to characterise the extracellular proteomic response to compound exposure. For each protein with dose-dependent extracellular concentrations induced by compound application, we defined the benchmark dose (BMD) as the lowest compound concentration that perturbed the extracellular protein concentration compared to DMSO controls. All 28 compounds caused dose-dependent perturbation of at least one protein, according to an analysis workflow that considered eight different monotonic parametric curves (**Figure 3A**). In total, 650 out of 895 detected proteins (73%) showed statistically significant dose-dependent changes in extracellular concentration for at least one compound. Actinomycin D, cucurbitacin I, and staurosporine caused a large number of significantly perturbed protein levels at the lowest tested dose; these were also the compounds that caused the most pronounced decrease in cell counts, indicating that they are highly cytotoxic at the concentrations tested. Ten proteins were perturbed by more than 50% of compounds **(Table S4)**. These frequently perturbed proteins reflect biological processes characteristic of hepatocellular stress, including inflammatory signaling (CASP1, CXCL16, DPP4), extracellular matrix organization and remodeling (BMP1, PCOLCE, CLEC3B), cell–cell adhesion and junctional integrity (NECTIN1), hepatocellular injury (GOT1, also known as AST), and liver secretory function (BCHE, ANXA4) ^9,28–32^. These results show that extracellular protein profiling captures compound dose-dependent responses, enabling quantitative potency comparisons across compounds and revealing a set of proteins whose extracellular levels are frequently perturbed by compound exposures.

**Figure 3:**
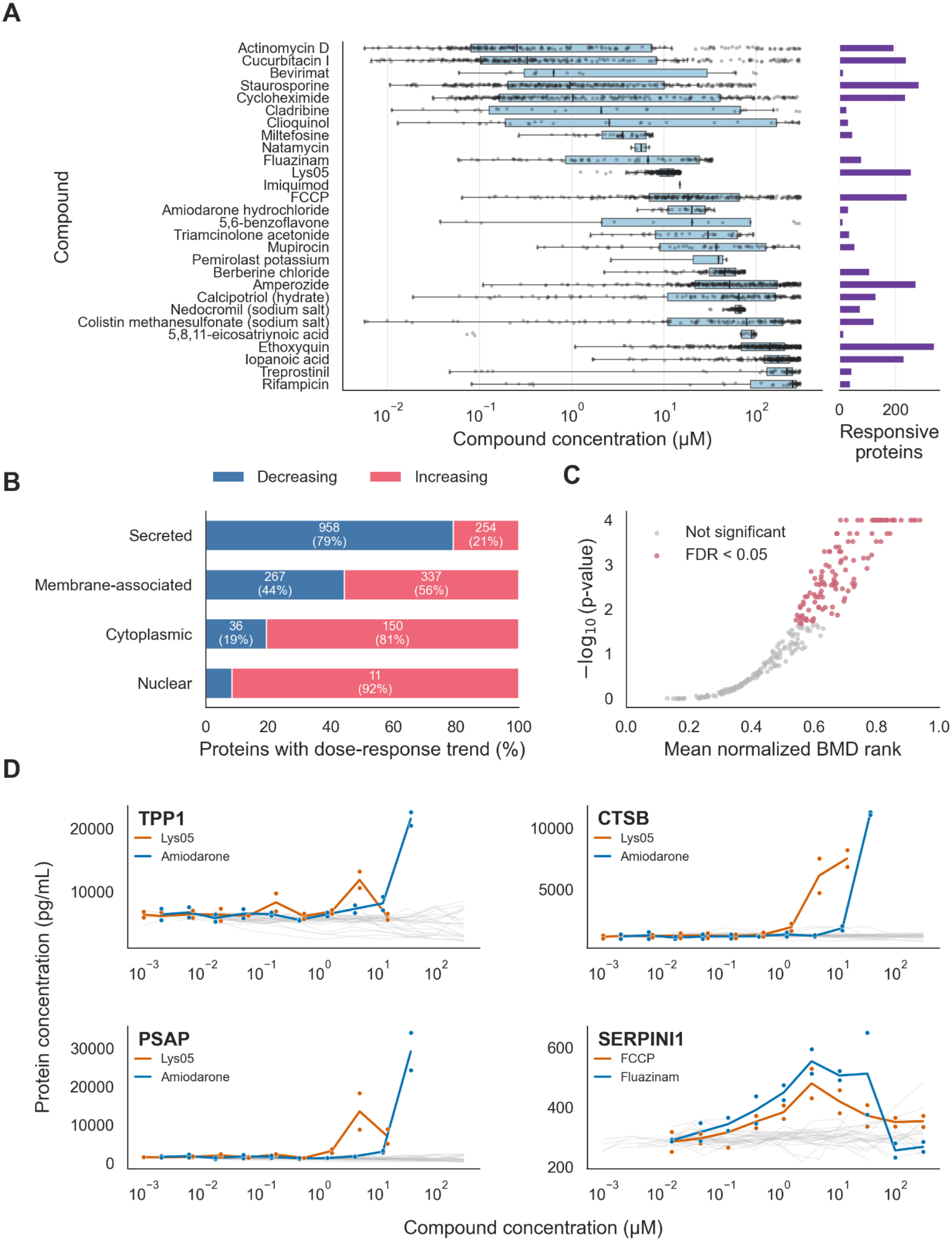
Chemical exposure induces dose-dependent changes in extracellular protein concentrations. (A) Distributions of benchmark doses (BMDs) for proteins exhibiting significant dose–response relationships, shown separately for each compound and ordered by median BMD. Points represent individual proteins, boxes show the median and interquartile range, and whiskers extend to 1.5 times the interquartile range. (B) Percentage of dose-responsive protein–compound pairs that decreased or increased with compound concentration, grouped by exclusive subcellular-location annotation. Values within the bars show the number and percentage of pairs in each direction. (C) Relationship between each protein’s mean normalized BMD rank across compounds and the −log10 permutation p-value for enrichment toward higher compound concentrations. Proteins significant after false-discovery-rate correction are highlighted (FDR < 0.05). (D) Representative concentration–response profiles for TPP1, CTSB, PSAP, and SERPINI1. Points show measured protein concentrations, coloured lines connect mean concentrations for the highlighted compounds, and grey lines show responses to the remaining compounds.

#### 2.2 Extracellular protein responses to compound exposure vary with subcellular origin

We next investigated whether the direction of compound-induced changes in extracellular protein abundance depended on where proteins normally reside within the cell. To investigate this, we identified proteins with exclusive subcellular annotations and compound dose-dependent extracellular levels, then counted how many fitted dose–response curves increased or decreased relative to negative controls. We found that proteins annotated exclusively as secreted predominantly decreased with increasing compound concentration, whereas cytoplasmic and nuclear proteins predominantly increased (protein-label permutation test, p < 0.0001; **Figure 3B**). Membrane-associated proteins were not enriched in either direction (**Figure 3B**). Thus, proteins located progressively farther from the extracellular space were increasingly likely to accumulate in the media following chemical treatment. Although initially counterintuitive, this pattern is consistent with treatment-induced cellular stress or injury causing leakage of intracellular proteins, ^33^ and a global attenuation of protein synthesis that reduces the output of proteins constitutively secreted by cells during homeostasis ^34^.

We next examined whether any exclusively secreted proteins showed consistent concentration-dependent increases across multiple compounds, indicating that they may be actively released in response to chemical exposure. Interleukin-11 (IL-11) increased with compound concentration for all four compounds that perturbed it. IL-11 has previously been shown to be secreted by stressed or damaged hepatocytes in response to oxidative, lipotoxic, and drug-induced injury ^35,36^. Heparin-binding EGF-like growth factor (HBEGF) increased for all seven compounds that perturbed it. It is involved in hepatocyte survival, proliferation, and tissue repair following injury ^37^. Stanniocalcin-1 (STC1) and stanniocalcin-2 (STC2) also increased consistently, for seven of seven and six of eight compounds, respectively. STC1 is induced by oxidative stress and can modulate inflammatory and cell-survival responses, whereas STC2 is a cytoprotective component of the unfolded protein response that is induced by endoplasmic-reticulum stress, oxidative stress, and hypoxia, including in primary hepatocytes ^38–40^. These proteins therefore provide candidate signals through which responses measured in a single cell type could be linked to potential effects on other cell types and tissues, helping generate hypotheses about systemic responses to chemical exposure from *in vitro* screening data.

#### 2.3 Extracellular protein perturbation patterns converge across compounds at higher concentrations

We hypothesised that extracellular proteins might follow a characteristic potency ranking across compounds, such that some are consistently perturbed at relatively lower or higher compound concentrations. Proteins that responded to at least five compounds (n = 275) were ranked by the lowest perturbing compound concentration within each compound, and compared to null distributions with permuted ranks. This identified 118 proteins that were perturbed at higher concentrations relative to other proteins perturbed by the same compound (FDR < 0.05; **Figure 3C**), whereas no proteins were significantly associated with perturbation at lower compound concentrations. Proteins with the strongest evidence for higher-concentration perturbation included proteins involved in extracellular-matrix remodeling (e.g., MMP2), receptor-mediated signaling (e.g., NRP1, EPHB6), and inflammatory or acute-phase processes (e.g., CXCL8, C4A). Over-representation analysis identified enrichment of the GO biological processes “humoral immune response” (26 of 33 eligible proteins; FDR = 0.021) and “antimicrobial humoral response” (16 of 18; FDR = 0.047). One possible explanation is that hepatocytes produce complement, chemokines, antimicrobial factors and other circulating innate-immune proteins, and differentiated HepaRG cultures mount a robust acute-phase secretory response following inflammatory stimulation ^41,42^. Overall, these results are consistent with the idea that lower exposure concentrations are more likely to reflect specific compound modes-of-action, whereas higher concentrations are more likely to reflect general cell stress-associated processes that are shared across compounds ^43,44^.

#### 2.4 Extracellular protein profiles contain interpretable signals related to known compound modes-of-action

To assess whether extracellular protein profiles capture specific mechanistic responses to chemical perturbation, we examined selected groups of compounds with related modes-of-action in more depth. Amiodarone hydrochloride and Lys05 both disrupt lysosomal function ^45,46^ and they selectively increased the extracellular abundance of the lysosomal proteins TPP1, PSAP, and CTSB, at lower doses than their effects on general markers of hepatocyte stress such as GOT1 and ALB (**Figure 3D**). Similarly, the mitochondrial uncouplers FCCP and fluazinam ^47,48^ both specifically increased extracellular SERPINI1 at pre-cytotoxic doses (**Figure 3D**). Although SERPINI1 is primarily expressed in the brain rather than in the liver, genetic links between SERPINI1 and neurodegenerative diseases characterised by mitochondrial dysfunction ^49,50^ suggest a potential relationship between mitochondrial stress and SERPINI1 regulation.

Cucurbitacin I and staurosporine are both potent inducers of apoptosis ^51,52^, but produced distinct extracellular protein responses at lower compound concentrations. Cucurbitacin I perturbed a canonical set of inflammatory cytokines, including IL-6, IL-8, CCL2, and CX3CL1, consistent with previous literature ^53–56^, whereas staurosporine preferentially affected proteins associated with innate immune activation, including ST2, CRP, and complement components ^57,58^. These divergent profiles show that compounds with a shared broad phenotypic outcome can nevertheless produce distinct extracellular signatures, revealing potential mechanistic differences within the group. Together, these examples show that extracellular protein profiles contain interpretable signals that can be used to gain mechanistic insights into specific compound modes-of-action.

### 3. Imaging and extracellular proteomics capture complementary responses at similar concentrations

#### 3.1 Compound potency is broadly concordant across cell morphology and extracellular proteomics

We asked whether Cell Painting or extracellular proteomics tended to detect compound responses at lower concentrations. For each compound and data type, we summarised the distribution of feature-level BMDs using the minimum and the 2.5th, 5th, 10th, and 25th percentiles (**Figure S5A**). Lower percentiles emphasise the features perturbed at the lowest concentrations, whereas higher percentiles reflect a broader fraction of the measured response. Agreement between the two data types increased progressively across these summaries (**Figure 4A**), from essentially no agreement for the minimum BMD (Pearson r = −0.07, p = 0.72; **Figure 4B**) to the strongest agreement at the 25th percentile (Pearson r = 0.66, p = 0.00015; **Figure 4C**). The largest differences between the two data types generally occurred for compounds that perturbed only a small number of features (**Figure S5B**). Across compounds, the number of measured BMDs was inversely correlated with the difference between Cell Painting and extracellular proteomics (Pearson r = −0.61, p = 0.00053), suggesting that comparisons are less stable when relatively few features respond. Cycloheximide was an exception to this pattern - despite perturbing many features in both datasets (176 Cell Painting features and 233 proteins), the difference between the two data types increased at higher BMD percentiles (**Figure S5C**).

**Figure 4:**
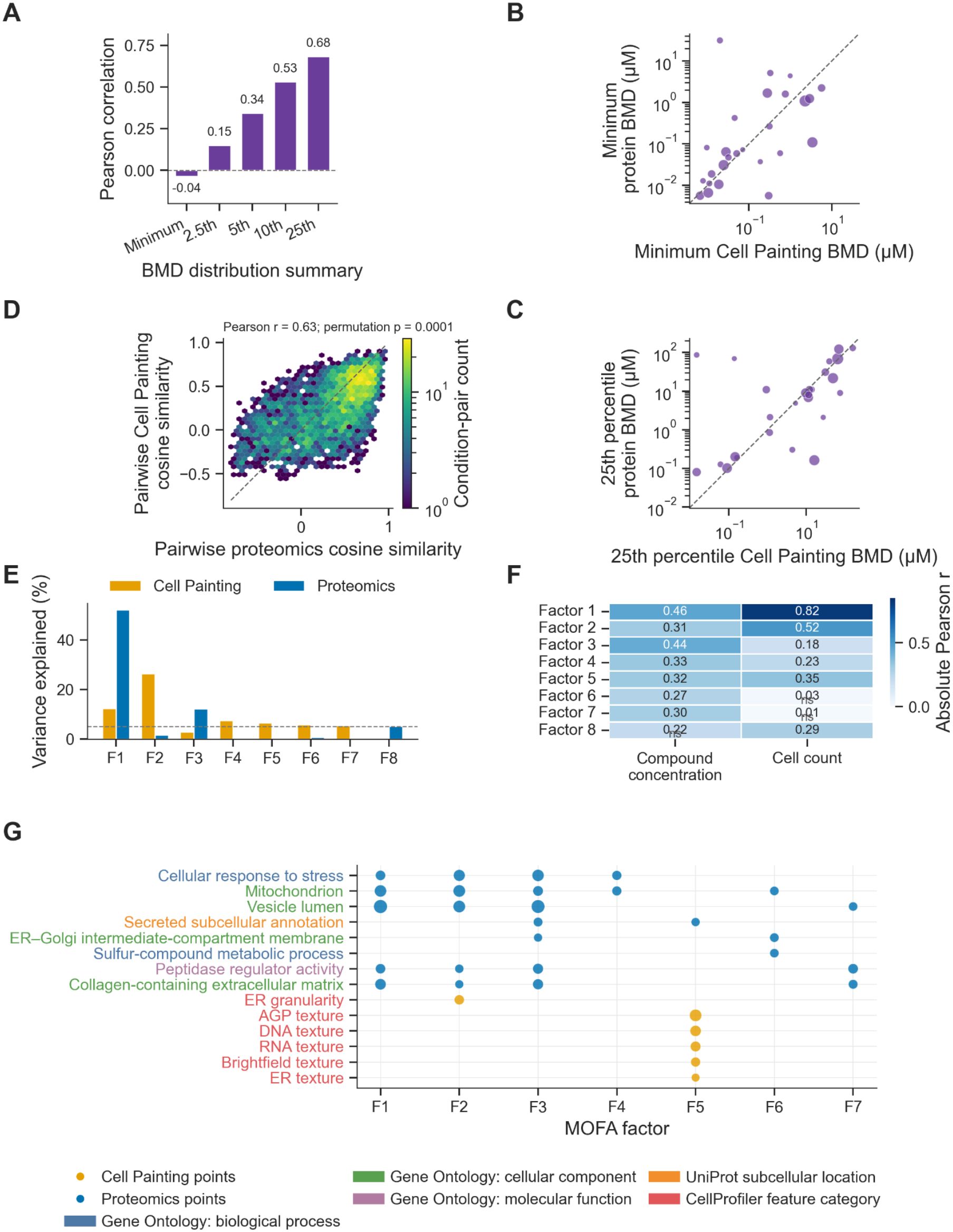
Cell Painting and extracellular proteomics capture concordant compound potency and treatment relationships while resolving complementary biological responses. (A) Pearson correlation between Cell Painting and proteomics BMD summary statistics, calculated using the minimum and the 2.5th, 5th, 10th, and 25th percentiles of each compound’s BMD distribution. Compounds were included only when at least four BMDs were available in both modalities. (B–C) Comparison of compound-level BMDs between modalities using the minimum (B) and 25th percentile (C). Point size represents the mean number of BMDs available across the two modalities, and the dashed line indicates equality. (D) Agreement between pairwise cosine similarities calculated from 84 matched, non-cytotoxic compound–concentration profiles. Hexagon colour represents the number of condition pairs, the dashed line indicates equality, and the reported permutation p-value was obtained by permuting condition labels. (E) Percentage of variance in Cell Painting and proteomics explained by the eight MOFA factors accounting for at least 5% of the variance in either modality. The dashed line denotes 5% variance explained. (F) Absolute Pearson correlations between combined MOFA factor scores and compound concentration or cell count. Values within cells show the correlation coefficients; associations that were not significant after FDR correction are marked “ns”. (G) Selected significant enrichments among the features contributing to treatment-associated MOFA factors. Point position identifies the enriched factor, point size represents −log10(FDR-adjusted p-value), and point colour distinguishes Cell Painting from proteomics. Text colour indicates the annotation source: Gene Ontology biological process, cellular component, or molecular function; UniProt subcellular location; or CellProfiler feature category.

Because cycloheximide inhibits protein synthesis ^59^, this divergence may reflect a data-type-specific biological effect rather than sparse sampling alone. Overall, neither Cell Painting nor extracellular proteomics consistently detected compound responses at lower concentrations, and agreement was strongest when concentration sensitivity was summarised across a broader fraction of responsive features.

#### 3.2 Cosine similarity analysis reveals shared and data type-specific treatment groupings

Previous work has shown that clustering of cell profiles based on cosine similarity tends to group perturbations with similar mode-of-action together ^60–62^. We hence next explored whether Cell Painting and proteomics captured similar mode-of-action information at the whole profile level, which we hypothesized would result in similar cosine-similarity-based clustering of treatments across the two data types. To test this, we compared pairwise cosine similarities and clustering patterns for 84 bioactive conditions (compound-concentration pairs) whose mean cell count remained at least 70% of the plate-specific median in DMSO-treated controls. Visual inspection of the cosine-similarity clustermaps showed that many conditions occupied similar broad groups across modalities, although some compound concentration series clustered differently (**Figure S6A-B**). Consistent with this observation, pairwise similarities showed moderate agreement between modalities (Pearson r = 0.63, permutation p-value = 0.0001; **Figure 4D**). We also tested whether concentrations of individual compounds grouped more closely in one modality after accounting for differences in the overall similarity distributions. We found no evidence that either modality was generally more self-consistent across compounds (permutation p-value = 0.37). At the level of individual compounds, cladribine and rifampicin concentrations were clustered more tightly in Cell Painting than in proteomics (FDR adjusted p-value = 0.020 and 0.018, respectively), whereas no compound clustered significantly more tightly in proteomics (**Figure S6C**). Overall, these results indicate that Cell Painting and secreted proteomics capture similar broad relationships among treatment conditions, while differences in the clustering of individual treatment conditions suggest that the two modalities have some complementary information.

#### 3.3 Integrated factor analysis identifies shared and data type-specific cellular responses

We wanted to understand which biological processes contributed to the observed differences in compound-profile clustering across the two data types. To investigate this, we used multi-omics factor analysis (MOFA) ^63^, which identifies latent factors representing major patterns of variability shared across, or specific to, integrated datasets. Eight MOFA factors each explained more than 5% of the variance in either the Cell Painting or protein data, with Factor 1 being the only factor explaining >5% in both data types (**Figure 4E**). The remaining factors were dominated by one data type, indicating that they represented patterns detected mainly by either imaging or proteomics, with proteomics being more common. This factor structure therefore suggests that the two data types capture one prominent shared response alongside several largely data-type-specific responses.

We next determined which factors captured compound treatment-related variation and whether these responses primarily reflected general cellular stress or cytotoxicity. For each compound, we calculated the Pearson correlation between factor scores and log10 compound dose and then averaged the absolute correlations across compounds. Factors 1–7 were significantly associated with compound dose (mean absolute Pearson r = 0.27–0.46, FDR < 0.05; **Figure 4F**), indicating that most factors captured some treatment-related signal. Although Factors 2 and 4–7 explained substantially more variance in Cell Painting, their associations with compound dose were consistently stronger in proteomics (**Figure S7A**), suggesting that some of the additional variability represented by the Cell Painting-dominant factors was unrelated to treatment. We then assessed whether the treatment-associated factors tracked changes in cell number by correlating factor scores with mean cell count per well. Factors 1–5 were significantly associated with cell count, with Factor 1 showing the strongest association (absolute Pearson r = 0.82), followed by Factors 2 and 5 (r = 0.52 and 0.35, respectively; **Figure 4F**). In contrast, Factors 6 and 7 were associated with compound dose but showed little relationship with cell count (absolute Pearson r = 0.03 and 0.01), indicating that these factors captured treatment responses that were largely independent of general cell viability.

Finally, we examined the feature weights to identify broad biological patterns associated with the different factors. Among the cell-count-associated factors (Factors 1–5), different compounds contributed most strongly to the concentration-dependent responses, with no pair showing significant agreement after FDR correction (**Figure S7B**). This indicates that these factors were not simply redundant measures of the same cytotoxic response, but instead captured distinct compound-dependent patterns within a broader stress-associated response. Consistent with this interpretation, Factors 1–4 showed broadly similar enrichment for stress-response, mitochondrial, and vesicle-lumen proteins, rather than resolving into clearly distinct pathway-level signatures (FDR < 0.05; **Figure 4G**, **Figure S8**). Factor 5 showed a different pattern, with enrichment for proteins annotated as secreted and, in Cell Painting, for texture features across multiple channels. Factors 6 and 7, which were associated with concentration but not cell count, showed enrichment for ER–Golgi transport and sulfur metabolism, and for peptidase regulation and extracellular-matrix proteins, respectively. Overall, the factor structure supports the presence of several overlapping but non-identical stress-associated responses, together with concentration-dependent patterns that were largely independent of cell count.

## Discussion

Our study demonstrates that broad extracellular protein profiling can provide a scalable and mechanistically informative readout of cellular responses to chemical perturbation. Across 28 compounds and ten concentrations, 650 of 895 detected proteins (73%) showed a significant concentration-dependent response to at least one compound, and extracellular profiles recovered compound-specific signals related to lysosomal perturbation, inflammatory signalling, and other known biological responses. The direction of these responses depended strongly on protein localisation: secreted proteins predominantly decreased with increasing compound concentration, whereas cytoplasmic and nuclear proteins predominantly increased (permutation p < 0.0001), consistent with extracellular profiles capturing both regulated secretory responses and stress- or injury-associated release of intracellular proteins. Comparison with Cell Painting showed similar levels of agreement in bioactivity-inducing concentrations and whole-profile treatment relationships (Pearson *r* = 0.66 and 0.63, respectively), while integrated factor analysis identified both shared and data-type-specific treatment responses. Together, these findings establish extracellular protein profiling as a high-content approach for compound mode-of-action analysis that captures both specific mechanistic responses and broader changes in cellular state, while benefiting from paired intracellular measurements for biological context.

Different molecular and cellular profiling approaches, including morphology, transcriptomics, metabolomics, and proteomics, are used to evaluate hundreds to tens of thousands of compounds for drug discovery and safety assessment applications ^61,64–67^. In our previous studies pairing cell morphology with other data types, we generally observed broad agreement in compound relationships alongside assay-specific responses that reflected different aspects of cell biology ^19,68,69^. Rather than pointing to a single optimal profiling technology, these findings support a tiered strategy in which inexpensive, highly scalable assays are used to identify bioactive and cytotoxic conditions across large experimental spaces, followed by targeted application of more mechanistically focused profiling approaches that are difficult to deploy at scale.

Within such a framework, extracellular proteomics offers several unique advantages for investigating compound mode of action. First, it measures factors released by exposed cells, providing a potential way to connect otherwise separate cell-type-specific *in vitro* assays. This may become increasingly valuable as efforts to reduce animal studies expand the use of reductionist *in vitro* models that do not directly capture communication between tissues ^70,71^.

Although extracellular profiling cannot reproduce systemic interactions in the way that *in vivo* or multi-organ microphysiological systems can, it can identify secreted proteins with the potential to influence neighbouring or distant cells and thereby generate hypotheses about cross-tissue effects. The consistent induction of proteins such as IL-11, HBEGF, STC1, and STC2 across multiple compounds illustrates how cell-type-specific screens could identify candidate intercellular signals for follow-up in more complex systems. Second, conditioned-media sampling is non-destructive, allowing extracellular changes to be followed over time and paired with terminal intracellular measurements ^72,73^. Longitudinal profiling could therefore help distinguish early, pathway-specific responses from later adaptive, stress, or injury-associated effects and provide greater insight into how molecular perturbations develop into broader changes in cell state and function. Finally, extracellular proteins may offer a particularly direct route to *in vivo* translation because proteins released from cultured cells can, in some cases, also be measured in circulating human plasma. A classic example is the intracellular enzymes AST and ALT, which are released from damaged hepatocytes *in vitro* and are routinely measured in blood as indicators of hepatocellular injury ^74^. Previous biomarker studies have shown that extracellular proteins identified in *in vitro* models can subsequently be detected and evaluated in human samples ^7,8^, providing a potential bridge between mechanistic cell-based studies and clinically observable responses.

A challenge that we faced was how to compare the concentrations that induce bioactivity across two high-dimensional data types. Percentile-based summaries of the concentrations that perturb individual features provide a single summary statistic per compound that can be compared across data types, but the choice of which percentile to use inevitably trades sensitivity to specific target- or pathway-associated responses against robustness to noise. This is illustrated by colistin methanesulfonate, where inflammatory proteins including PLA2G2A and CCL20 responded at the lowest concentrations, followed by wound-healing and fibrosis-associated proteins including SEMA3E, CCN1, and MMPs at intermediate concentrations, and broad protein changes coincident with cytotoxicity at the highest concentrations. Higher-percentile summaries overestimated the concentration at which a coherent, interpretable biological response occurred by more than two orders of magnitude. However, for compounds with relatively few responsive features, lower-percentile summaries were unstable under small changes to the curve-fitting pipeline because feature-level BMD distributions often contained long left tails driven by a few borderline-significant responses. Whether those features passed the final thresholds under a given implementation could shift the POD estimate by several orders of magnitude. Similar challenges have been recognised in regulatory toxicology, where omics-derived PODs are increasingly being considered for safety assessment and can inform acceptable exposure levels^75^. In this context, variation of several orders of magnitude is clearly unacceptable, motivating greater attention to how bioinformatics choices, including curve fitting, feature selection, and summary statistics, influence the resulting estimates ^76,77^. More generally, our results show that a single concentration-response summary cannot fully capture the progression from specific low-concentration responses to broader stress-associated effects at higher concentrations, and that the most appropriate summary depends on whether the goal is a robust, reproducible estimate of a single bioactivity-inducing concentration or mechanistic interpretation.

Several limitations of this study should be considered. We used a single liver-derived cell model, a relatively small set of compounds, and a single exposure duration, limiting our ability to assess how generalisable the observed response patterns are across experimental contexts and chemical space. The nELISA panel also represents a targeted subset of the proteome, enriched for cytokines and other extracellular proteins, and therefore does not capture the full range of intracellular and secreted responses. Larger studies spanning additional cell models, chemical classes, exposure durations, and protein panels will be helpful in more comprehensively mapping which extracellular responses are broadly conserved and which are context specific. Pairing extracellular measurements with complementary intracellular readouts may also help distinguish treatment-induced signalling responses from broader changes associated with cellular stress and injury.

## Conclusion

Broad extracellular protein profiling captured concentration-dependent responses to chemical perturbation and recovered interpretable signals related to compound mode of action, including lysosomal, inflammatory, and stress-associated responses. The direction of extracellular protein changes depended on baseline subcellular localisation, showing that these profiles integrate regulated secretion with stress- and injury-associated release of intracellular proteins. Pairing extracellular proteomics with Cell Painting provided complementary information about intracellular cell state and helped place these extracellular responses in a broader biological context. Together, these findings support extracellular protein profiling as a scalable and mechanistically informative approach for compound mode-of-action analysis, with paired intracellular measurements providing additional context for interpretation.

## Acknowledgements

The OASIS Consortium is designed and executed by a broad group of scientists beyond the authors of this work (https://oasisconsortium.org/); we are very grateful for their input and contributions. This work was supported in part by the Health and Environmental Sciences Institute’s (HESI) Emerging Systems Toxicology for the Assessment of Risk (eSTAR) Committee. HESI is a nonprofit organization whose mission is to collaboratively create science-based solutions to various challenges affecting human health and the environment. HESI’s activities are organized around scientific committees composed of scientists from academia, NGOs, government, and industry. A list of supporting organizations (public and private) is available at http://hesiglobal.org.

## Funding

The OASIS Consortium gratefully acknowledges a grant from the Massachusetts Life Sciences Center Bits to Bytes Capital Call program, which funded the data production (to S.S.). We appreciate funding to support data analysis and interpretation from members of the OASIS Consortium. A list of public and private partners to OASIS is available at https://oasisconsortium.org/. This work has been supported by the French government, through the 3IA Cote d’Azur Investments in the project managed by the National Research Agency (ANR) with the reference number ANR-23-IACL-0001. AB was supported by Khalifa University grant KU-INT-FSU-2025-022. NZ was supported by National Institute of General Medical Sciences (NIGMS), National Institutes of Health grant T32GM141746. This work was supported in part by the European Molecular Biology Laboratory (J.E., G.O.).

We acknowledge the AWS Registry of Open Data (RODA) program for hosting the Cell Painting Gallery data.

## Code & Data Availability

All original code and the proteomics data has been deposited at https://github.com/broadinstitute/2027_Grigoryan_Proteomics.

Raw images, image analysis intermediates, and CellProfiler-derived measurements have been deposited at https://broadinstitute.github.io/cellpainting-gallery and can be found at accession number ‘cpg0033-oasis-pilot’ in the “2025_07_29_OASIS_HepaRG_Ptx_AD2” dataset folder.

Any additional information required to reanalyze the data reported in this paper is available from the corresponding author upon request.

## Materials and Methods

### Cell culture

NoSpin HepaRG cells (Lonza Catalog #: NSHPRG, LOT# HNS1026) were thawed and plated into 384-well PhenoPlates (Revvity Catalog # 6057300) at an initial cell density of 3000 cells/well in a volume of 40 µL per well, using HepaRG™ Basal Medium with supplement (Lonza Catalog #: MH100) and further supplemented with HepaRG Thawing and Plating Medium Supplement (Lonza Catalog #: MHTAP). The cells were incubated at the Broad Institute’s Center for the Development of Therapeutics for 24 hours at 37C/5% CO2. Media was exchanged on the cells on Day 1 after plating for 40 µL/well of HepaRG™ Basal Medium with supplement (Lonza Catalog #: MH100) and further supplemented with HepaRG™ Preinduction and Toxicity Medium Supplement (Lonza Catalog #: MHPIT) using a Biotek EL406 plate washer. A second media exchange was performed on Day 4 after plating.

### Compound selection and treatment

On Day 8 after plating, the media was aspirated and the assay plate was transferred to a Beckman Coulter Echo acoustic liquid handler for compound transfer, and MHPIT media was returned to the cells. A total of 36 chemical compounds were tested, including 28 compounds assayed across 10 concentrations, 8 compounds tested at a single concentration **(Table S1).** All treatments were performed in biological duplicate, randomly distributed across 2 replicate plates, with 32 DMSO (Dimethyl sulfoxide) wells per plate with 0.3% in all wells used as the vehicle control and some untreated wells (40 per plate). Two plates were used in total, each corresponding to one replicate. Each plate contained all compounds at multiple concentrations, along with DMSO and untreated wells, and had randomised well positions. After 24 hours of compound exposure, supernatant was extracted from the wells and saved for proteomics analysis, and cells underwent the Cell Painting process.

### Proteomics platform

Secreted proteins in cell-culture supernatants were measured using the Nomic Bio high-throughput proteomics platform, which comprised 984 nELISA assays, including assays for cytokines, chemokines, and other signaling proteins. The nELISA technology pre-assembles antibody pairs on spectrally encoded microparticles, spatially separating non-cognate antibodies to reduce reagent-driven cross-reactivity and enabling hundreds of ELISAs to be measured in parallel by flow cytometry, as described previously (Dagher et al., 2025). Nomic Bio processed the assay data and returned quantified protein concentrations in pg/mL, and in raw nELISA signal (fluorescence intensity in log2MFI). Protein concentrations were derived using assay-specific standard curves. For pg/mL concentrations, measurements below or above the assay-specific limits of detection were thresholded to the corresponding dilution-adjusted lower or upper limit of detection (LLOD or ULOD), respectively. Each nELISA assay has an assay-specific baseline, maximum signal, and dynamic range. Signals with too few beads detected by the cytometer for accurate quantification were censored due to low bead counts. To support comparisons across assays with widely variable dynamic range, the nELISA signal was scaled to the range of the calibration standard, resulting in values between roughly 0 and 1 for each assay (referred to as the Scaled nELISA Signal).

### Proteomics data processing

Protein features were represented by UniProt accession identifiers. The raw concentration matrix was used to identify wells without detectable measurements for specific proteins. Of the 984 protein assays, 61 had either >ULOD or <LLOD across all DMSO and compound-treated wells and were filtered out. A further 28 protein assays were excluded because at least one well for that assay had a low bead count. After these filtering steps, 895 protein assays remained. Twenty-four wells were identified as having failed compound exposures due to precipitation in the source plates and were filtered out, leaving 744 wells. Protein measurements were considered ‘detected’ if they either had a reported raw concentration value or if they were above the upper limit of detection (>ULOD). This definition was used for the missing value analysis and the baseline analysis in DMSO wells. To account for systematic differences between assay plates while retaining treatment-associated variation, an ordinary least-squares model was fitted separately for each retained protein. The model contained categorical terms for compound identity, tested concentration, and assay plate. The plate-associated component was estimated as the difference between the fitted values from the full model and those from a reduced design matrix in which the plate columns were removed. This estimated component was subtracted from the observed Scaled nELISA signal, yielding plate-corrected normalized signals for downstream analyses.

### Cell Painting and image acquisition

After supernatant removal, cells were processed using the Cell Painting assay ^20^ with the PhenoVue Cell Painting JUMP Kit (Revvity, PING23), with modifications. Briefly, 30 µL of 0.5 µM MitoTracker in MHPIT medium was added directly to cells and incubated at 37 °C and 5% CO₂ for 20 min. Final dye concentrations were: PhenoVue Fluor 568–Phalloidin (6.6 nM), PhenoVue Hoechst 33342 (0.8 µg/mL), PhenoVue Fluor 555–WGA (1.2 µg/mL), PhenoVue Fluor 512–Nucleic Acid Stain (1 µM), and PhenoVue Fluor 488–Concanavalin A (20 µg/mL).

Imaging was performed on a Revvity Opera Phenix in widefield mode using a 20× water-immersion objective (NA 1.0). Nine fields were acquired per well using a 2160 × 2160-pixel camera with 2 × 2 binning, producing 1080 × 1080-pixel images. Images were acquired in the Hoechst 33342, Alexa 488, Alexa 568, Alexa 647, 488-long (Ex/Em 488/570–630 nm), and brightfield channels.

### Image analysis

Cell Painting images were processed to extract morphological profiles using the open-source software CellProfiler (version 4.2.4) ^12^. Image analysis followed a previously established protocol, including flat field correction to normalize illumination ^11^. Nuclei were segmented using Cellpose (version 2.3.2) ^78^, implemented as a plugin within CellProfiler ^79^, with the pre-trained “nuclei” model and a minimum object size threshold of 1500 pixels. Cell boundaries were then segmented and a total of 5695 morphological features were extracted per well across all compartments and imaging channels. These features included fluorescence intensity, texture, granularity, density, and spatial location (see CellProfiler documentation for details: https://cellprofiler-manual.s3.amazonaws.com/CellProfiler-4.2.4/index.html). Cell counts were derived directly during the segmentation process and used for downstream cytotoxicity analysis. Image processing was parallelized using the Distributed-CellProfiler framework ^80^, and the full pipelines are available from the Cell Painting Gallery ^81^.

### Image-based profile processing

Precomputed well-level profiles (*\*_normalized.csv*) were downloaded from the Cell Painting Gallery accession *cpg0033-oasis-pilot*, dataset *2025_07_29_OASIS_HepaRG_Ptx_AD2*. Before deposition in the Gallery, single-cell CellProfiler measurements were median-aggregated to produce well-level profiles. Features containing missing or infinite values were removed, as were features with an absolute coefficient of variation below 0.001 among DMSO-treated controls on any plate. Profiles were then normalized within each plate by subtracting the median and dividing by the median absolute deviation of the corresponding DMSO controls. The downloaded plate-level profiles were combined and filtered using Pycytominer v1.2.3. Features with more than 5% missing values, low variance, or high pairwise correlation were removed; correlated features were identified using a Pearson correlation threshold of 0.9. Plate effects were subsequently corrected for using the ordinary least-squares procedure described for the proteomics data.

### Dose-response analysis

The *fastBMD* R package ^82^ was used to detect the concentration at which individual proteins and individual CellProfiler features responded to compound exposures. The same curve-fitting workflow was used in each case. For each input feature, eight different parametric models were fit to the data and the best fitting model was chosen based on the lowest Akaike Information Criterion (AIC). Models with a lack-of-fit p-value below 0.1 were excluded due to poor fit.

Benchmark dose (BMD) values were then calculated from the selected models using a benchmark response (BMR) defined as a deviation of two standard deviations from the control mean (“sample.mean” method), with concentrations evaluated on a log10 scale.

### Point-of-departure comparison between modalities

For each compound and modality, the distribution of accepted feature-level benchmark concentrations was summarized using the minimum and the 2.5th, 5th, 10th, 25th and 50th percentiles. The number of distinct features with an accepted BMD was also recorded.

Compound-level summaries were paired between secreted proteomics and Cell Painting when a value was available for both modalities. Agreement between modalities was evaluated separately for each summary statistic using Pearson correlation. The association between the number of responsive features and the absolute difference between modalities was evaluated by correlating the mean number of feature-level BMDs across the two modalities with the absolute log10 ratio of their compound-level summaries. For analyses requiring a single bioactivity threshold, the 10th percentile of the feature-level BMD distribution was used as the modality-specific point of departure.

### Direction of protein responses by subcellular localization

The relationship between protein subcellular localization and dose–response direction was evaluated among accepted protein–compound concentration–response models. Responses were classified as increasing or decreasing according to the direction of the fitted dose–response curve. Proteins were annotated using a fixed UniProt subcellular-localization snapshot and assigned to one of four mutually exclusive categories: secreted, membrane-associated, cytoplasmic or nuclear ^83^. Proteins annotated to more than one of these compartments were excluded from this analysis. Each accepted protein–compound pair was counted as a separate response. Differences in the proportions of increasing and decreasing responses among localization categories were tested by permuting localization labels among unique proteins while retaining all protein–compound response pairs. An empirical p-value was calculated from 10,000 permutations using a +1 correction.

### Relative rank of protein bioactivity concentrations

To identify proteins that were consistently perturbed relatively early or late across compounds, proteins were ranked by BMD within each compound and ranks were normalized from 0, representing the lowest BMD, to 1, representing the highest BMD. Only proteins with BMDs for at least five compounds were included. Mean normalized ranks were compared with null distributions generated by 10,000 global permutations of protein–compound ranks. One-sided empirical p-values for early and late ranks were adjusted separately across eligible proteins using the Benjamini–Hochberg procedure. Enrichment among proteins with significantly late ranks was assessed using one-sided Fisher exact tests, with all proteins eligible for the rank analysis used as the background. Differences in the overall rank distributions of protein-set members and non-members were additionally assessed using one-sided Mann–Whitney U tests. Protein sets comprised Gene Ontology and Human Phenotype Ontology terms and Comparative Toxicogenomics Database drug-induced-liver-injury gene sets. Sets containing fewer than five eligible proteins were excluded, and p-values were adjusted using the Benjamini–Hochberg procedure.

### Cross-modality comparison using cosine similarity

Cross-modality similarity was assessed for compound–concentration conditions at or above the lower of the secreted-proteomics and Cell Painting 10th-percentile BMDs. Conditions with mean cell counts below 70% of the corresponding plate-level DMSO median were excluded. Replicate profiles were centred to the plate-specific median DMSO profile and averaged by compound and concentration. Pairwise cosine similarities were calculated separately for the two modalities, and profiles were hierarchically clustered using average linkage on cosine distance. Agreement between the similarity matrices was quantified using Pearson correlation, with significance assessed using 9,999 condition-label permutations and uncertainty estimated using 2,000 compound-level bootstrap samples. Within-compound compactness was defined as the mean similarity among the retained concentrations of a compound and standardized against similarities between different compounds. Differences in compactness between modalities were assessed using permutation tests and Benjamini–Hochberg correction. For selected compounds, the Cell Painting features contributing to within-compound similarity were evaluated individually and by imaging channel and feature class using permutation tests.

### Integrated factor analysis

Multi-omics factor analysis (MOFA) was performed using mofapy2 v0.7.2 ^63^. The analysis included 540 matched compound-treated samples, with 436 Cell Painting features and 895 extracellular protein measurements modelled as Gaussian views. A 10-factor model was fitted using automatic relevance determination and spike-and-slab sparsity priors, with a random seed of 42. Factor activity was related to exposure concentration and cell count using Pearson correlations with permutation testing and Benjamini–Hochberg correction. Factors were interpreted from their feature weights and enrichment of protein pathways, drug-induced-liver-injury gene sets, subcellular-localization categories, and Cell Painting feature classes. Enrichment was evaluated using one-sided Mann–Whitney U tests comparing absolute weights within and outside each feature set, followed by Benjamini–Hochberg correction.

