## Supplementary Tables and Figures for "Extracellular protein profiling for compound mode-of-action analysis"

#### Tables

**Table S1.** Compounds tested with their respective names, catalog ID, SMILES structure, information whether compounds were JUMP control compounds, and tested concentrations.

| Compounds | Source | Vendor/Catalog ID | Purity | SMILES | JUMP control | Tested Concentrations (µM) |
|---|---|---|---|---|---|---|
| 5,6-benzoflavone | Sigma | N3633 | ≥98% | O=C1C=C(Oc2ccc3ccccc3c12)c4ccccc4 | No | 0.015;0.046;0.137;0.412;1.235;3.704;11.111;33.333;100;300 |
| 5,8,11-Eicosatriynoic acid | Cayman | 90200 | ≥95% | CCCCCCCCCCCCCCCCCCCC(=O)O | No | 0.015;0.046;0.137;0.412;1.235;3.704;11.111;33.333;100;300 |
| Actinomycin D | Sigma | A9415 | ≥95% | CC(C)[C@H]1NC(=O)[C@@H](NC(=O)c2ccc(C)c3OC4=C(C)C(=O)C(N)=C(C(=O)N[C@H]5[C@@H](C)OC(=O)[C@H](C(C)C)N(C)C(=O)CN(C)C(=O)[C@@H]6CCCN6C(=O)[C@H](NC5=O)C(C)C)C4=Nc23)[C@@H](C)OC(=O)[C@H](C(C)C)N(C)C(=O)CN(C)C(=O)[C@@H]7CCCN7C1=O | No | 0.015;0.046;0.137;0.412;1.235;3.704;11.111;33.333;100;300 |
| Amiodarone Hydrochloride | Sigma | A8423 | ≥98% | C(=O)(C=1C=2C(OC1CCCC)=CC=CC2)C3=CC(I)=C(OCCN(CC)CC)C(I)=C3.Cl | No | 0.002;0.006;0.017;0.051;0.154;0.463;1.389;4.167;12.5;37.5 |
| Amperozide Hydrochloride | SantaCruz | sc-203512 | | CCNC(=O)N1CCN(CC1)CCCC(C2=CC=C(C=C2)F)C3=CC=C(C=C3)F.Cl | No | 0.015;0.046;0.137;0.412;1.235;3.704;11.111;33.333;100;300 |
| Berberine chloride | Sigma | B3251 | ≥98.0% (TLC), 97.0-102.0% (perchloric acid titration) | COC1=C(C=[N+](CCC2=C3C=C4C(OCO4)=C2)C3=C5)C5=CC=C1OC.[Cl-] | No | 0.004;0.011;0.034;0.103;0.309;0.926;2.778;8.333;25;75 |
| Cladribine | Sigma | 220467 | ≥95% (HPLC) | Clc1nc2[n](cnc2c(n1)N)[C@@H]3O[C@@H]([C@H](C3)O)CO | No | 0.015;0.046;0.137;0.412;1.235;3.704;11.111;33.333;100;300 |
| Cucurbitacin I | Cayman | 14747 | ≥98% | O=C(C1(C)C)C(O)=C[C@]2([H])C1=CC[C@]([C@@](C[C@@H](O)[C@]3([H])[C@](O)(C)C(/C=C/C(C)(O)C)=O)(C)[C@]3(C)C4)([H])[C@@]2(C)C4=O | No | 0.015;0.046;0.137;0.412;1.235;3.704;11.111;33.333;100;300 |
| Cycloheximide | Sigma | 239764 | ≥98% (HPLC) | C[C@H]1C[C@@H](C(=O)[C@@H](C1)[C@@H](CC2CC(=O)NC(=O)C2)O)C | No | 0.015;0.046;0.137;0.412;1.235;3.704;11.111;33.333;100;300 |

| | | | | | | |
| --- | --- | --- | --- | --- | --- | --- |
| Ethoxyquin | Sigma | 31519 | | CCOc1ccc2NC(C)(C)C=C(C)c2c1 | No | 0.015;0.046;0.137;0.412;1.235;3.704;11.111;33.333;100;300 |
| FCCP | Sigma | C2920 | ≥98% (HPLC) | FC(F)(F)Oc1ccc(N\N=C(/C#N)C#N)cc1 | No | 0.015;0.046;0.137;0.412;1.235;3.704;11.111;33.333;100;300 |
| Fluazinam | Sigma | 34095 | | [O-][N+](=O)c1cc(c(Cl)c(c1Nc2ncc(cc2Cl)C(F)(F)F)[N+]([O-])=O)C(F)(F)F | No | 0.015;0.046;0.137;0.412;1.235;3.704;11.111;33.333;100;300 |
| Lys05 | Sigma | SML2097 | ≥98% (HPLC) | [Cl-].[Cl-].[Cl-].Clc1cc2nccc(c2cc1)[N+H2]CC[N+H](CC[N+H2]c3c4c(ncc3)cc(cc4)Cl)C | No | 0.001;0.002;0.007;0.021;0.062;0.185;0.556;1.667;5;15 |
| Rifampicin | Sigma | R3501 | ≥95% (HPLC) | CO[C@H]1\C=C\O[C@@]2(C)Oc3c(C)c(O)c4c(O)c(NC(=O)C(C)=C\C=C\[C@H](C)[C@H](O)[C@@H](C)[C@@H](O)[C@@H](C)[C@H](OC(C)=O)[C@@H]1C)c(\C=N\N5CCN(C)CC5)c(O)c4c3C2=O | No | 0.015;0.046;0.137;0.412;1.235;3.704;11.111;33.333;100;300 |
| Staurosporine | Selleck | S1421 | | CC12C(C(CC(O1)N3C4=CC=CC=C4C5=C6C(=C7C8=CC=CC=C8N2C7=C53)CNC6=O)NC)OC | No | 0.015;0.046;0.137;0.412;1.235;3.704;11.111;33.333;100;300 |
| Bevirimat | Selleck | S9010 | | CC(=C)C1CCC2(C1C3CCC4C5(CCC(C(C5CCC4(C3(CC2)C)C)(C)C)OC(=O)CC(C)(C)C(=O)O)C)C(=O)O | No | 0.015;0.046;0.137;0.412;1.235;3.704;11.111;33.333;100;300 |
| Calcipotriol (hydrate) | Cayman | 10009599 | ≥98% | C=C1[C@@H](O)C[C@H](O)C/C1=C/C=C2CCC[C@@]3(C)[C@@]\2([H])CC[C@]3([H])[C@H](C)/C=C/[C@@H](O)C4CC4.O | No | 0.015;0.046;0.137;0.412;1.235;3.704;11.111;33.333;100;300 |
| Clioquinol | Selleck | S4601 | | C1=CC2=C(C(=C(C=C2Cl)I)O)N=C1 | No | 0.015;0.046;0.137;0.412;1.235;3.704;11.111;33.333;100;300 |
| Colistin Methanesulfonate (sodium salt) | Cayman | 17180 | | CC[C@H](CCCCC(N[C@H](C(N[C@H](C(N[C@H](C(N[C@H]1CCNC([C@H]([C@H](O)C)NC([C@@H](NC([C@@H](NC([C@@H](NC([C@H](NC([C@@H](NC1=O)CCNCS([O-])(=O)=O)=O)CC(C)C)=O)CC(C)C)=O)CCNCS([O-])(=O)=O)=O)CCNCS([O-])(=O)=O)=O)=O)=O)CCNCS([O-])(=O)=O)=O)[C@H](O)C)=O)CCNCS([O-])(=O)=O)=O)C.CC(CCCCC(N[C@H](C(N[C@H](C(N[C@H](C(N[C@H]2CCNC([C@H]([C@H](O)C)NC([C@@H](NC([C@@H](NC([C@@H](NC([C@H](NC([C@@H](NC2=O)CCNCS([O-])(=O)=O)=O)CC(C)C)=O)CC(C)C)=O)CCNCS([O-])(=O)=O)=O)CCNCS([O-])(=O)=O)=O)=O)=O)CCNCS([O-])(=O)=O)=O)[C@H](O)C)=O)CCNCS([O-])(=O)=O)=O)C.[Na+].[Na+].[Na+].[Na+].[Na+].[Na+].[Na+].[Na+].[Na+].[Na+] | No | 0.015;0.046;0.137;0.412;1.235;3.704;11.111;33.333;100;300 |
| Imiquimod | Cayman | 14956 | | NC1=NC2=C(C3=C1N=CN3CC(C)C)C=CC=C2 | No | 0.001;0.002;0.007;0.021;0.062;0.185;0.556;1.667;5;15 |
| Iopanoic Acid | Selleck | S5497 | ≥98% | CCC(CC1=C(C(=C(C=C1I)I)N)I)C(=O)O | No | 0.015;0.046;0.137;0.412;1.235;3.704;11.111;33.333;100;300 |

| | | | | | | |
|---|---|---|---|---|---|---|
| Miltefosine | Selleck | S3056 | | CCCCCCCCCCCCCCCCOP(=O)([O-])OCC[N+](C)(C)C | No | 0;0.001;0.003;0.01;0.031;0.093;0.278;0.833;2.5;7.5 |
| Mupirocin | Selleck | S4297 | | CC(C1C(O1)CC2COC(C(C2O)O)CC(=CC(=O)OCCCCCCCCC(=O)O)C)C(C)O | No | 0.015;0.046;0.137;0.412;1.235;3.704;11.111;33.333;100;300 |
| Natamycin | Cayman | 11634 | ≥95% | O=C(O[C@H](C)C/C=C/C=C/C=C/C=C/[C@H](O[C@@]1([H])[C@@H](O)[C@@H](N)[C@H](O)[C@@H](C)O1)C[C@]([C@H](C(O)=O)[C@@H](O)C2)([H])O[C@]2(O)C[C@@H](O)C3)/C=C/[C@@H]4[C@@H]3O4 | No | 0;0.001;0.003;0.01;0.031;0.093;0.278;0.833;2.5;7.5 |
| Nedocromil (sodium salt) | Cayman | 24005 | ≥98% | O=C(C=C(C([O-])=O)O1)C(C1=C2CCC)=CC3=C2N(CC)C(C([O-])=O)=CC3=O.[Na+].[Na+] | No | 0.004;0.011;0.034;0.103;0.309;0.926;2.778;8.333;25;75 |
| Pemirolast Potassium | Selleck | S4008 | | CC1=CC=CN2C1=NC=C(C2=O)C3=NN=N[N-]3.[K+] | No | 0.004;0.011;0.034;0.103;0.309;0.926;2.778;8.333;25;75 |
| Treprostinil | Cayman | 10162 | ≥98% | O=C(O)COC1=C(C[C@](C[C@@H](O)[C@@H]2CC[C@@H](O)CCCCC)([H])[C@]2([H])C3)C3=CC=C1 | No | 0.015;0.046;0.137;0.412;1.235;3.704;11.111;33.333;100;300 |
| Triamcinolone acetonide | Cayman | 18026 | ≥98% | CC1(C)O[C@]2([H])C[C@@]3([H])[C@]4([H])CCC5=CC(C=C[C@]5(C)[C@@]4(F)[C@@H](O)C[C@]3(C)[C@]2(C(CO)=O)O1)=O | No | 0.015;0.046;0.137;0.412;1.235;3.704;11.111;33.333;100;300 |
| Aloxistatin | Selleck | S7393 | | CCOC(=O)C1C(O1)C(=O)NC(CC(C)C)C(=O)NCCC(C)C | Yes | 5.1 |
| AMG900 | MedChemExpress | HY-13253 | 98.82% | CC1=CSC(C2=NN=C(C3=C2C=CC=C3)NC4=CC=C(C=C4)OC5=C(C=CC=N5)C6=CC=NC(N)=N6)=C1 | Yes | 5.1 |
| Dexamethasone | Selleck | S1322 | | CC1CC2C3CCC4=CC(=O)C=CC4(C3(C(CC2(C1(C(=O)CO)O)C)O)F)C | Yes | 5.1 |
| FK-866 | WuXi | lxu001-120-P1 | | O=C(NCCCCC1CCN(CC1)C(=O)c1ccccc1)\C=C\c1cccnc1 | Yes | 5.1 |
| LY2109761 | MedChemExpress | HY-12075 | 99.72% | N12N=C(C(C3=C4C=CC(OCCN5CCOCC5)=CC4=NC=C3)=C1CCC2)C6=NC=CC=C6 | Yes | 5.1 |
| NVS-PAK1-1 | MedChemExpress | HY-100519 | 99.85% | FC1=CC2=C(C=C1)N(CC(F)F)C3=C(C=C(Cl)C=C3)C(N[C@H]4CCN(C(NC(C)C)=O)C4)=N2 | Yes | 5.1 |
| Quinidine | MedChemExpress | HY-B1751 | 98.36% | C=C[C@H]1C[N@](CC[C@H]1C2)[C@@]2([H])[C@@H](O)C3=CC=NC4=CC=C(OC)C=C34 | Yes | 5.1 |
| TC-S-7004 | Tocris | 5088 | | O=C(NC3=CC(C(NCC4=CC(Cl)=CC=C4)=O)=CC=C3Cl)C2=CC1=CN=C(OC)N=C1NC2=O | Yes | 5.1 |

**Table S2. Active compounds showing dose-dependent decreases in nuclei count and increases in GOT1 release.** Twelve compounds that decreased nuclei count also showed dose-dependent increases in GOT1 release; their benchmark dose estimates for GOT1 release and nuclei count are shown.

| Compound | GOT1 Protein bmd | Nuclei Count bmd |
| --- | --- | --- |
| Amperozide | 2.2081659 | 0.17511382 |
| Calcipotriol (hydrate) | 4.44505063 | 0.07896822 |
| Colistin methanesulfonate (sodium salt) | 22.3808612 | 254.100178 |
| Cucurbitacin I | 0.02280248 | 0.01012687 |
| Cycloheximide | 6.16775872 | 0.02250221 |
| Ethoxyquin | 16.1215648 | 10.6319423 |
| FCCP | 1.62153326 | 0.36238723 |
| Fluazinam | 1.3025758 | 0.12672953 |
| Iopanoic acid | 18.6002429 | 106.960322 |
| Lys05 | 10.6497282 | 5.06606837 |
| Mupirocin | 18.8358378 | 0.13493907 |
| Triamcinolone acetonide | 2.12611178 | 4.01148184 |

**Table S3.** Reactome pathways enriched among the profiled protein panel (Fisher’s exact test, FDR < 0.05).

| Term | Overlap | Adjusted P-value |
| --- | --- | --- |
| Immune System | 388/2150 | 2.1065970675312465e-129 |
| Cytokine Signaling in Immune System | 193/776 | 2.126954110758571e-82 |
| Signaling by Interleukins | 144/452 | 6.010993821493053e-76 |
| Extracellular Matrix Organization | 95/300 | 8.383490782522113e-49 |
| Innate Immune System | 181/1149 | 6.711712355066728e-45 |
| Interleukin-4 and Interleukin-13 Signaling | 52/112 | 6.175948930931682e-36 |
| Signal Transduction | 273/2613 | 6.21717697823187e-35 |
| Regulation of IGF Transport and Uptake by Insulin-like Growth Factor Binding Proteins (IGFBPs) | 53/124 | 1.8120133290646593e-34 |
| Interleukin-10 Signaling | 34/46 | 4.565631281484093e-33 |
| Neutrophil Degranulation | 97/478 | 5.089375771275725e-32 |

**Table S4.** Ten most frequently responsive secreted proteins across compounds with names, UniProt IDs and functional annotations, indicating whether the effect was increasing or decreasing for the protein for each active compound.

| Protein | Uniprot | Name | # Number of increasing/decreasing compounds |
| --- | --- | --- | --- |
| CASP1 | P29466 | Caspase-1 | 17 (↑17, ↓0) |
| DPP4 (CD26) | P27487 | Dipeptidyl peptidase 4 | 16 (↑16, ↓0) |
| NECTIN1 | Q15223 | Nectin-1 | 16 (↑16, ↓0) |
| CLEC3B | P05452 | Tetranectin | 16 (↑0, ↓16) |
| ANXA4 | P09525 | Annexin A4 | 15 (↑15, ↓0) |
| PCOLCE (PCPE1) | Q15113 | Procollagen C-endopeptidase enhancer 1 | 15 (↑0, ↓15) |
| GOT1 | P17174 | Aspartate aminotransferase, cytoplasmic | 15 (↑15, ↓0) |
| CXCL16 | Q9H2A7 | C-X-C motif chemokine 16 | 15 (↑0, ↓15) |
| BMP1 | P13497 | Bone morphogenetic protein 1 | 15 (↑0, ↓15) |
| BCHE | P06276 | Cholinesterase | 15 (↑15, ↓0) |

### Figures

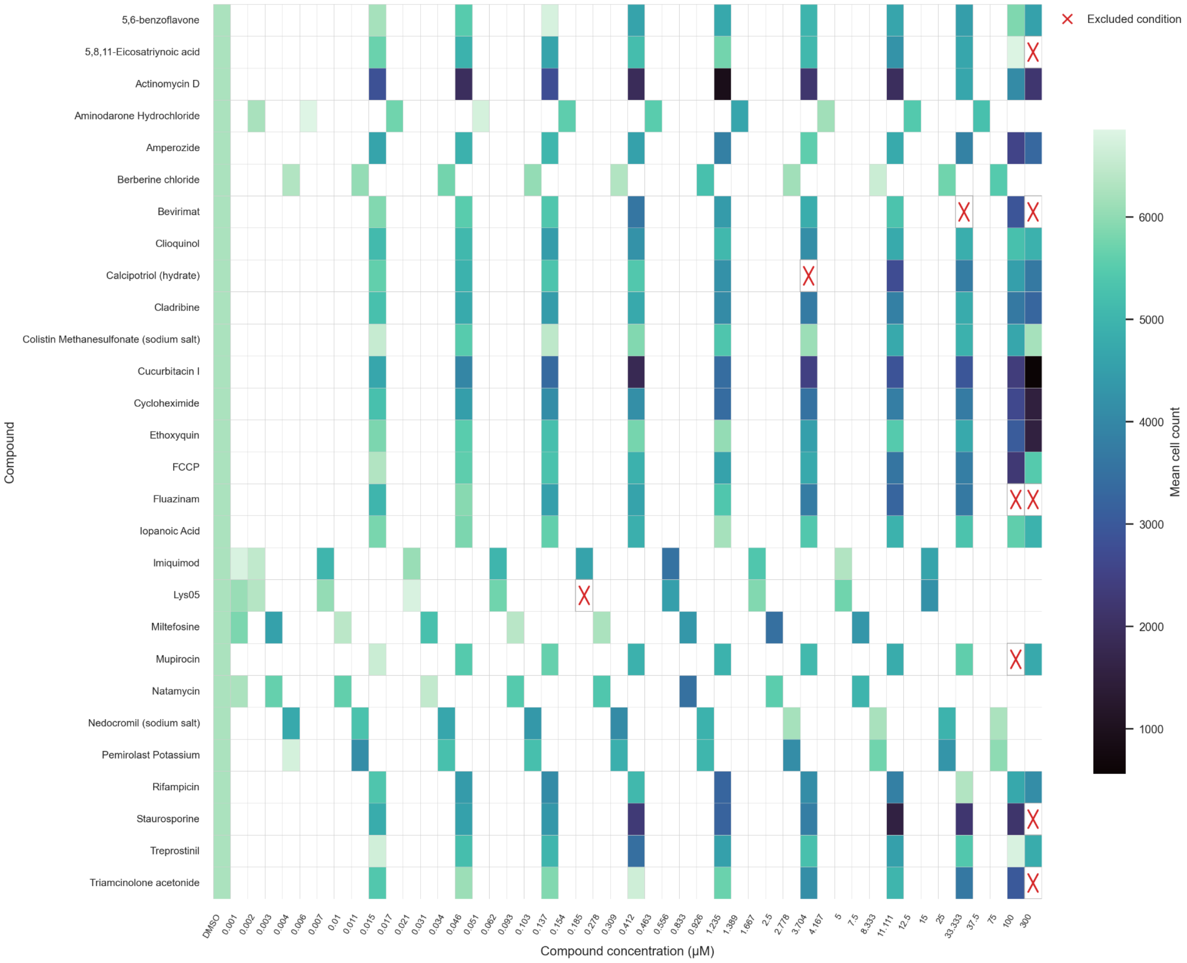


**Figure S1**. **Cell Painting cell counts across compounds and concentrations**. The heatmap displays the mean cell counts (using nuclei as a proxy) for each compound-concentration group, ordered by increasing concentration. White blocks indicate concentrations that were not tested, and red crosses indicate wells that were filtered out due to precipitation issues.

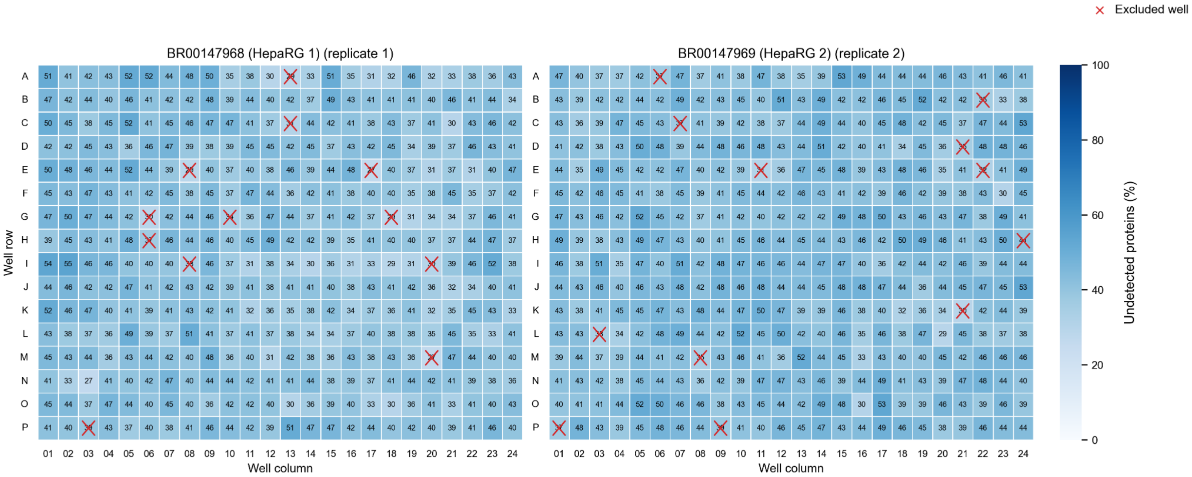


**Figure S2. Well-level proteomic missingness across assay plates**. Per-well average percentage of missing protein values in each well across plates BR00147968 and BR00147969. Red cross corresponds to wells that were filtered out due to precipitation issues

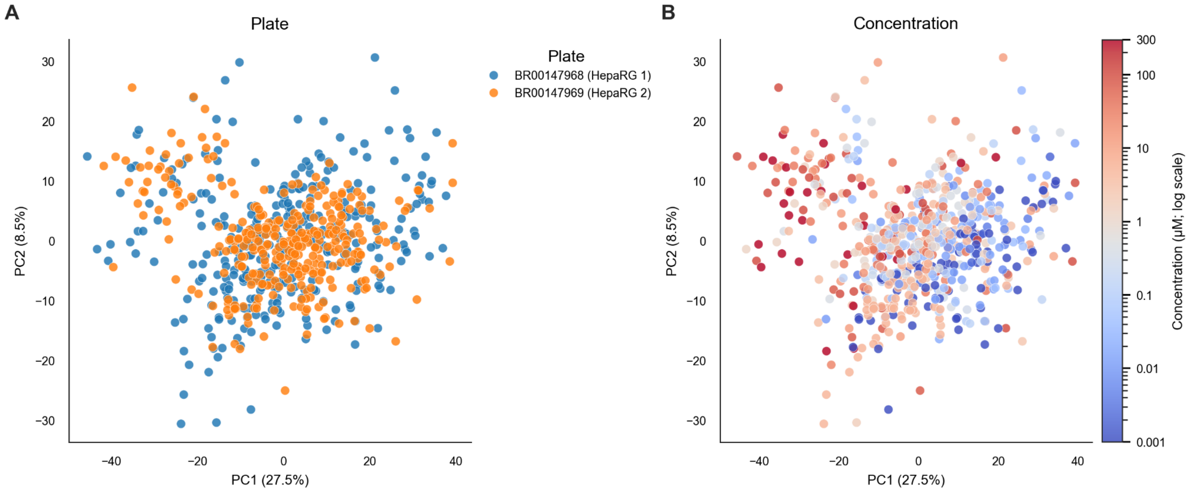


**Figure S3. Proteomics profiles show no strong batch- separation but more a treatment-related variation**. Principal component analysis of scaled proteomics profiles. Samples are projected onto the first two principal components and colored by (A) proteomics assay plate and (B) compound concentration. BR identifiers indicate the assay plate barcodes assigned during sample acquisition; HepaRG 1 and HepaRG 2 denote the two proteomics replicate plates. DMSO samples are shown at 0.001 µM for visualization on the log concentration scale. Axis labels report the percentage of variance explained by each principal component.

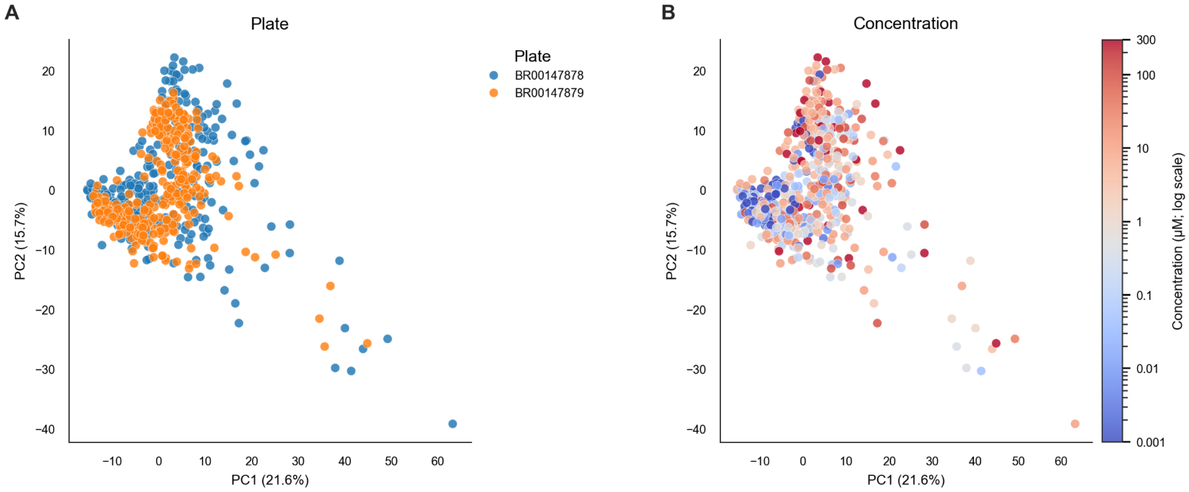


**Figure S4. Cell Painting profiles show no strong batch- separation but more a treatment-related variation.** Principal component analysis of scaled Cell Painting profiles. Samples are projected onto the first two principal components and colored by (A) Cell Painting assay plate and (B) compound concentration. BR identifiers indicate the assay plate barcodes assigned during image acquisition. DMSO samples are shown at 0.001 µM for visualization on the log concentration scale. Axis labels report the percentage of variance explained by each principal component.

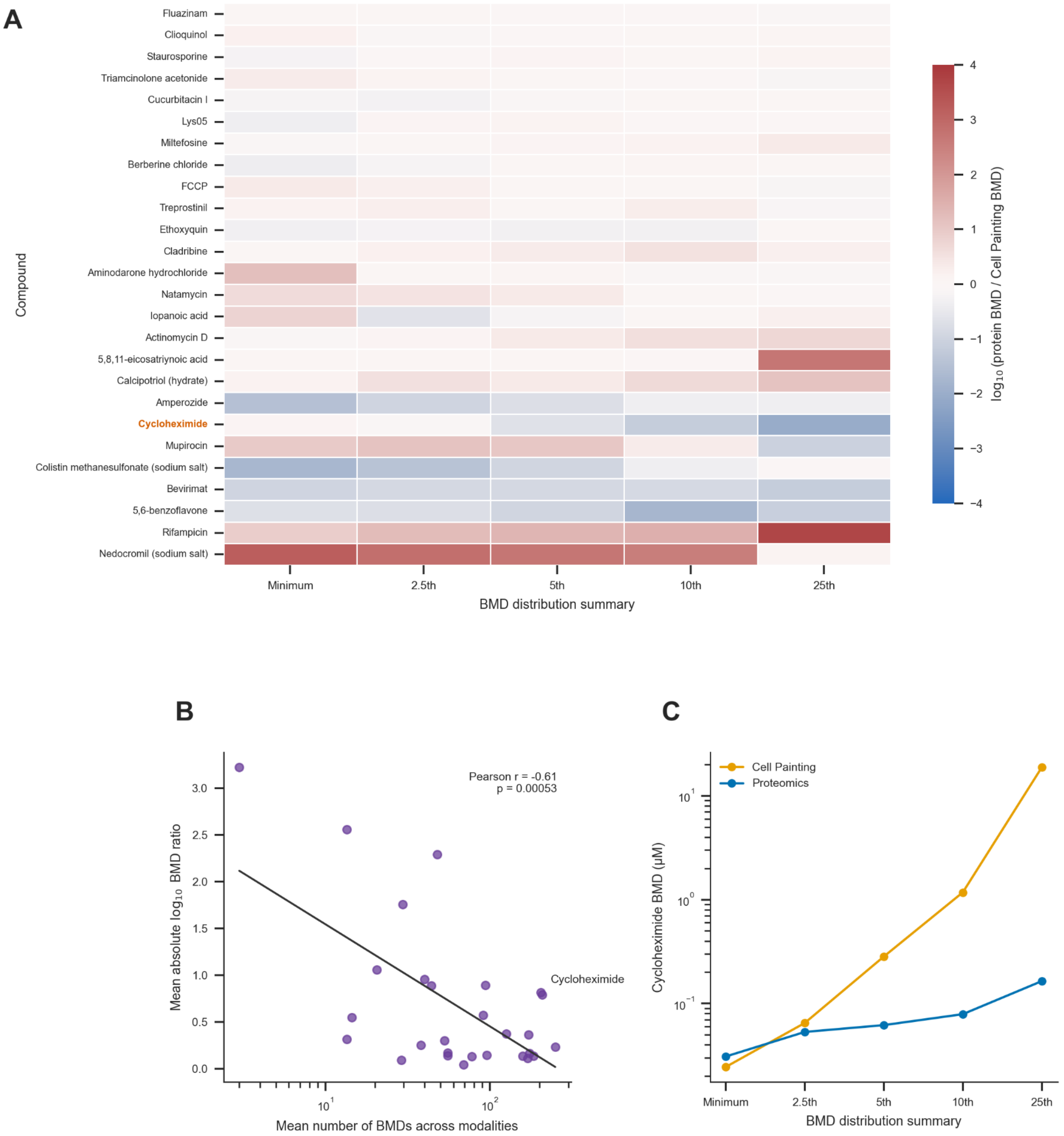


**Figure S5. Cross-modality differences in compound potency estimates. (A)** Heatmap showing, for each compound, the log10 ratio between proteomics-derived and Cell Painting-derived benchmark-dose (BMD) summaries across the minimum, 2.5th, 5th, 10th, and 25th percentiles of each compound's responsive-feature BMD distribution. Positive values indicate higher BMD estimates in proteomics than in Cell Painting, whereas negative values indicate lower BMD estimates in proteomics. Compounds are ordered by their mean absolute discrepancy across the five BMD summaries; Cycloheximide is highlighted. **(B)** Relationship between the mean number of responsive features detected across the two modalities and the mean absolute log10 BMD ratio across BMD summaries. Each point represents one compound, and the fitted line summarizes the Pearson correlation between feature number and cross-modality BMD disagreement. **(C)** Cycloheximide BMD summaries across distribution percentiles in Cell Painting and proteomics, illustrating a compound with divergent potency estimates between modalities.

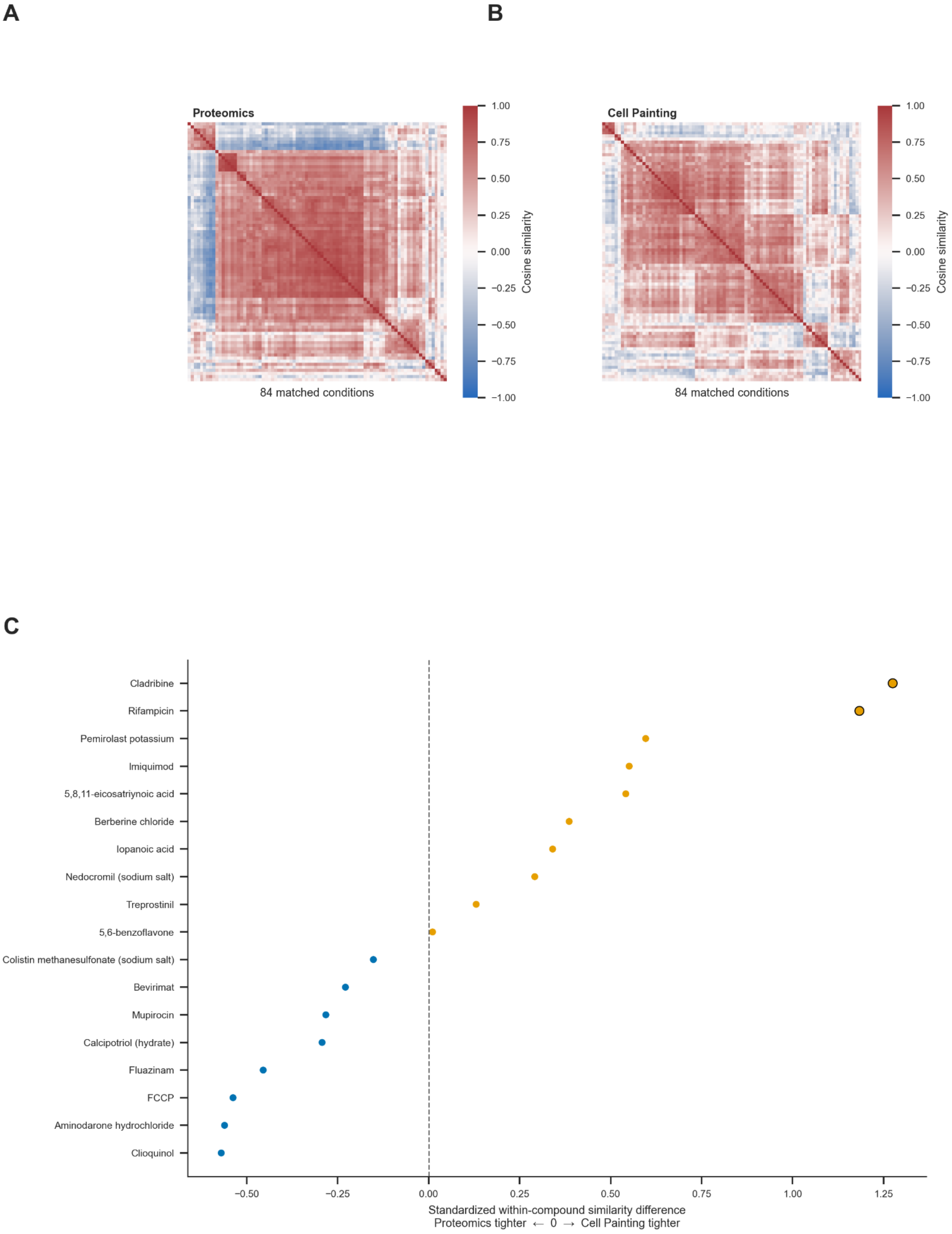



**Figure S6. Condition-level similarity structure in proteomics and Cell Painting. (A, B)** Clustered cosine-similarity matrices for matched compound-concentration conditions profiled by proteomics **(A)** and Cell Painting **(B).** Conditions were ordered independently within each modality by hierarchical clustering of the corresponding similarity matrix. **(C)** Compound-level comparison of within-compound compactness between modalities after standardizing condition-pair similarities relative to the between-compound background. Values left of zero indicate tighter concentration-response grouping in proteomics, whereas values right of zero indicate tighter grouping in Cell Painting. Point color denotes the modality with higher standardized within-compound similarity; black outlines indicate compounds significant after Benjamini-Hochberg correction at $FDR < 0.05$.

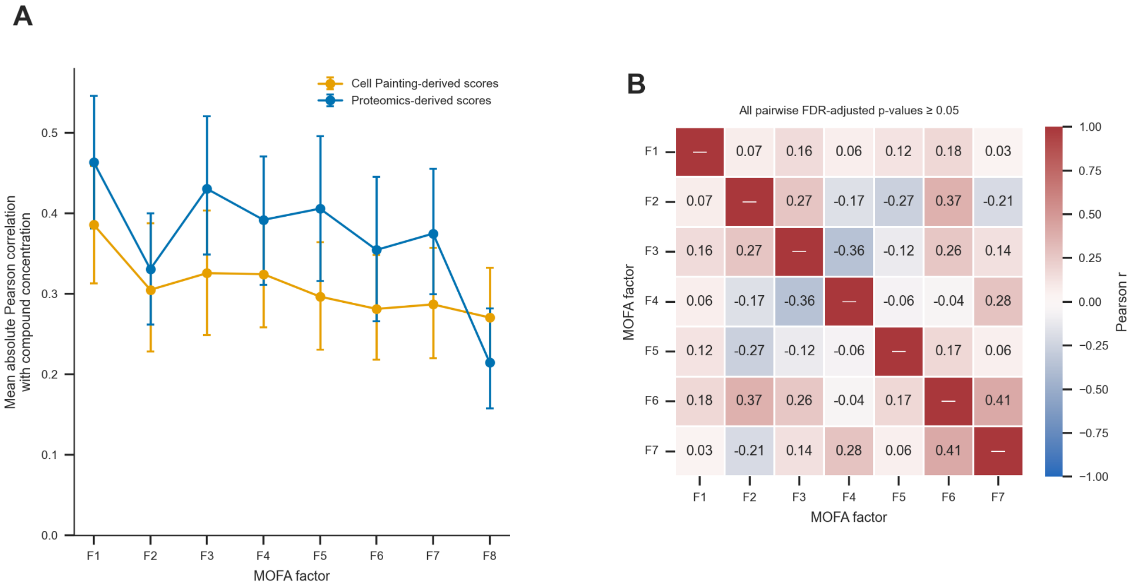


**Figure S7. Modality-specific dose associations and independence of MOFA factor responses.** **(A)** Mean absolute Pearson correlation between compound concentration and MOFA factor scores for factors 1-8, calculated separately from Cell Painting-projected and proteomics-projected factor scores. Points show mean correlations and error bars show confidence intervals from the exported MOFA dose-response association analysis. **(B)** Pairwise Pearson correlations between compound-level dose-response signatures of MOFA factors 1-7. Matrix entries show Pearson r values; no pairwise factor correlations were significant after Benjamini-Hochberg correction (all FDR-adjusted p-values >= 0.05).

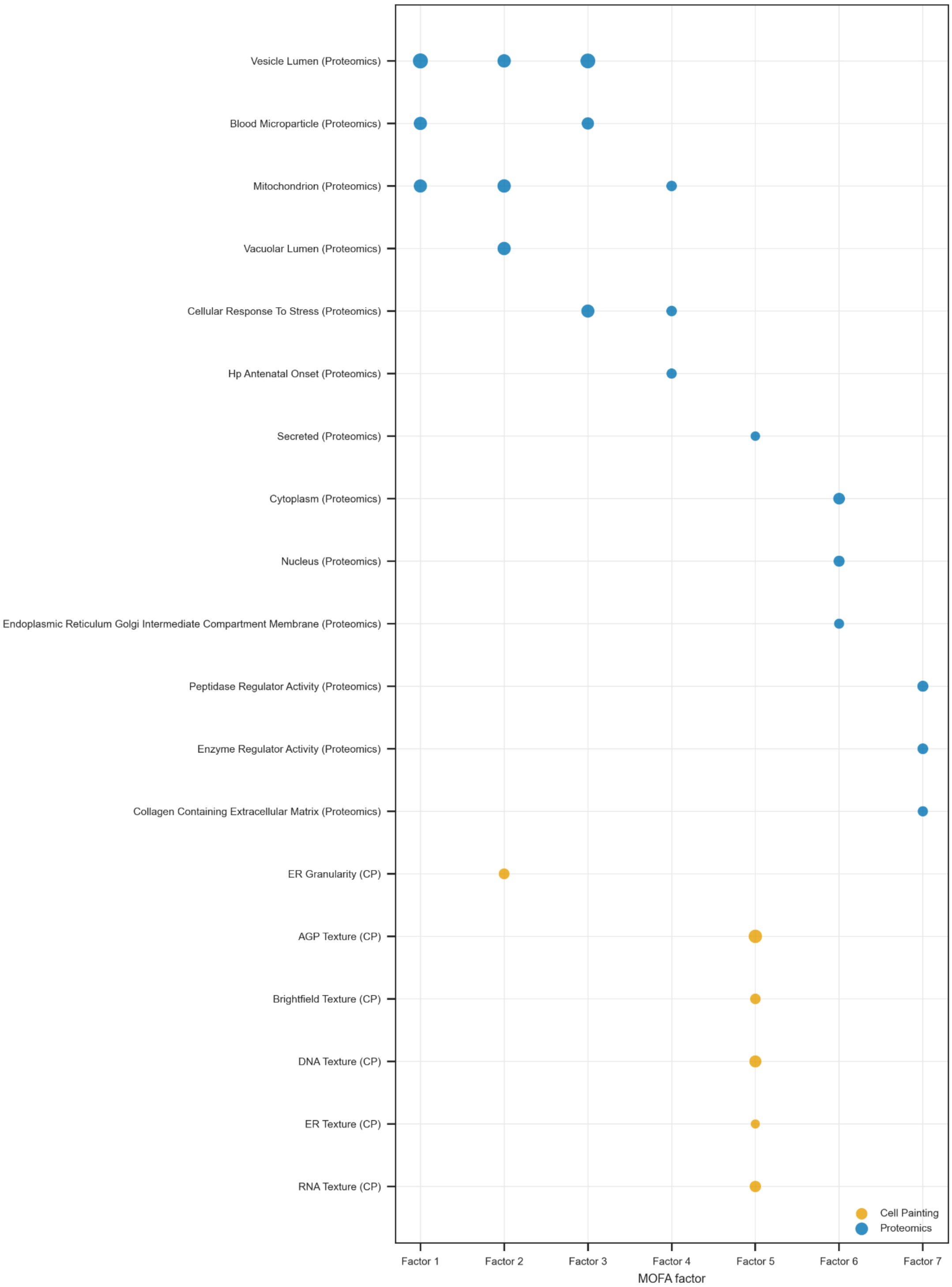


**Figure S8. Expanded enrichment summary for MOFA factors.** Significantly enriched proteomic gene sets and Cell Painting feature categories associated with MOFA factors 1-7. For proteomics, the three most significant terms per factor among significant results are shown; Cell Painting categories are shown when significant. Point position indicates the MOFA factor, color denotes modality, and point size scales with -log10 Benjamini-Hochberg-adjusted q-value. Proteomic enrichments include Gene Ontology and subcellular-localization annotations, whereas Cell Painting enrichments represent CellProfiler feature categories.
